# Beyond Classical Endocannabinoids: DHEA Highlights Distinct Effects of PUFA-Derived Lipids on Cannabinoid Receptor Signalling

**DOI:** 10.64898/2026.12.01.770686

**Authors:** Atnaf A Abate, Marina Santiago, Alfonso Garcia-Bennett, Mark Connor

## Abstract

Polyunsaturated fatty acids (PUFAs), including omega-3 (ω-3) and omega-6 (ω-6) fatty acids, contribute to neuronal signalling and regulation of inflammation. Eicosapentaenoic acid (EPA), docosahexaenoic acid (DHA), and γ-linolenic acid (γ-LA) are marketed as dietary supplements, including as a ratio of 9:3:1 EPA:DHA:γ-LA. However, their effects on the endocannabinoid system, which regulates neurotransmission, immune responses, and inflammation via cannabinoid receptors, remain incompletely understood. Although the effects of anandamide (AEA) and 2-arachidonoylglycerol (2-AG) are well established, those of other PUFA-derived compounds remain less understood. This study investigated the effects of PUFAs, their derivatives, and the 9:3:1 mixture on CB_1_ and CB_2_ receptor activity.

Membrane potential assays were performed using AtT-20 Flp-In T-REx cells induced with tetracycline to express varying levels of human CB_1_ or CB_2_ receptors or an empty vector. The operational model of agonism was used to estimate ligand efficacy (τ), where applicable.

CP55940, 2-AG, 2-AG ether, and AEA induced membrane hyperpolarisation through cannabinoid receptor signalling. EPA produced receptor-independent hyperpolarisation, whereas the DHA-derived metabolite DHEA also acted as a CB_1_ agonist. AEA and DHEA were lower-potency and lower-efficacy CB_1_ agonists. CP55940, 2-AG, and 2-AG ether showed the highest efficacy at both receptors and were the only ligands producing detectable CB_2_ responses. EPA, γ-LA, and γ-linolenoyl ethanolamide (γ-LEA) hyperpolarised AtT-20 cells through mechanisms independent of cannabinoid receptors. However, other PUFAs and metabolites, including the 9:3:1 mixture, produced no detectable response.

These findings demonstrate that the tested PUFAs and their derivatives exhibit distinct pharmacological profiles at cannabinoid receptors. While AEA and DHEA acted as CB_1_ agonists, with DHEA displaying lower potency and efficacy, EPA, γ-LA, and γ-LEA produced membrane hyperpolarisation through mechanisms independent of cannabinoid receptor activation.

**Highlights:**

- DHEA acts as a lower-potency, lower-efficacy CB_1_ agonist.
- Classical agonists show the highest efficacy at CB_1_ and CB_2_ receptors.
- Only CP55940, 2-AG and 2-AG ether produce detectable CB_2_ responses in this assay.
- EPA induces membrane hyperpolarisation independently of cannabinoid receptors.
- The 9:3:1 EPA:DHA:γ-LA mixture produces no detectable response.

## INTRODUCTION

Polyunsaturated fatty acids (PUFAs), including omega-3 (ω-3) and omega-6 (ω-6) fatty acids, are essential dietary components with a wide range of biological functions. These fatty acids serve as integral components of cell membranes and are precursors to bioactive lipid mediators that regulate inflammation, immune responses, neuronal signalling, and overall cellular homeostasis [1, 2]. Among the ω-3 and ω-6 PUFAs, eicosapentaenoic acid (EPA), docosahexaenoic acid (DHA), and gamma-linolenic acid (γ-LA) have received significant attention due to their therapeutic potential in the prevention and treatment of chronic inflammatory conditions, metabolic disorders, and neurodegenerative diseases [3, 4]. These PUFAs are commercially available as dietary supplements, such as the widely marketed 9:3:1 EPA:DHA:γ-LA ratio, which is promoted with claims of enhancing brain health [5]. However, the biological effects of these fatty acids may extend beyond their established nutritional and structural roles, as their metabolism generates a diverse range of bioactive lipid mediators with distinct biological activities.

The Endocannabinoid system (ECS) is a complex lipid-signalling network comprising cannabinoid receptors CB_1_ and CB_2_, their endogenous ligands (endocannabinoids), and the enzymes that synthesise and degrade them [6]. CB_1_ receptors are predominantly expressed in the central nervous system (CNS), where they regulate neurotransmitter release, synaptic plasticity, appetite, and pain perception. In contrast, CB_2_ receptors are primarily expressed in peripheral tissues, especially immune cells, and play a crucial role in modulating inflammation and immune responses [7, 8]. The most well-studied endocannabinoids, anandamide (AEA) and 2-arachidonoylglycerol (2-AG), are known to activate both CB_1_ and CB_2_ receptors, with AEA preferentially binding to CB_1_ receptors, and 2-AG serving as a potent agonist at both receptor subtypes [9, 10]. Beyond these classical endocannabinoids, other lipid-derived compounds, such as the EPA-derived ethanolamide (EPEA), DHA-derived ethanolamide (DHEA), and γ-LA-derived ethanolamide (γ-LEA), as well as novel compounds like 2-AG ether and 2-linoleoylglycerol (2-LG), have been reported to interact with cannabinoid receptors [11–15].

Studies have indicated that PUFAs and their derivatives can modulate ECS activity, potentially by influencing the lipid environment of cannabinoid receptors or through direct interaction with the receptors themselves [16, 17]. Although compounds such as 2-AG and AEA are well characterised as cannabinoid receptor ligands, the activity of several other PUFA-derived compounds at CB_1_ and CB_2_ receptors remains less well characterised. DHEA, a DHA-derived metabolite, has been reported to act as a CB_1_ agonist [18, 19]. However, its relative efficacy and the signalling mechanisms underlying its CB_1_ activity remain less well characterised. Other compounds, including EPEA, 2-AG ether, 2-LG, γ-LEA, EPA, DHA, and γ-LA, have also received comparatively less attention in the context of CB_1_ and CB_2_ receptor activity. In addition, the effects of the 9:3:1 EPA:DHA:γ-LA mixture, which is used in some dietary supplements, on CB_1_ and CB_2_ receptor activity have not been well characterised.

This study aims to bridge these gaps in knowledge by investigating the functional activity of PUFAs (EPA, DHA, γ-LA), their endocannabinoid-related derivatives (EPEA, DHEA, γ-LEA, 2-AG, 2-AG ether, and 2-LG), and the commercially available 9:3:1 ratio of EPA:DHA:γ-LA on CB_1_ and CB_2_ receptors. We hypothesise that these compounds exhibit distinct modulatory effects on receptor activity, with potential differences in receptor subtype specificity and functional outcomes. Specifically, we aim to elucidate whether these PUFAs and their derivatives act as agonists or antagonists of CB_1_ and CB_2_ receptors. By examining these interactions, this research will enhance our understanding of ECS modulation through dietary PUFAs and their derivatives, with the potential to inform therapeutic strategies for ECS-related disorders, including chronic pain, inflammation, and neurodegenerative diseases.

## METHODOLOGY

### Cell culture

AtT-20 Flp-In T-REx mouse pituitary adenoma cells were used as the parental cell line. Cells stably expressing human CB_1_ or CB_2_ receptors (AtT-20 CB_1_ and AtT-20 CB_2_, respectively) were generated as previously described [20]. Non-transfected AtT-20 Flp-In T-REx cells, originally obtained from the American Type Culture Collection (ATCC CRL-1795), and cells transfected with an empty pcDNA5/FRT/TO vector (AtT-20 EV) were used as control cells. Cells were cultured in T75 flasks with DMEM (Gibco, #11995-065) supplemented with 10% fetal bovine serum (FBS) (Gibco, #10099-141), 100 U/mL penicillin and 100 μg/mL streptomycin (1% P/S) (Gibco, #15140-122), 80 μg/mL hygromycin B (Invivogen, cat #ant-hg-1), and 5 μg/mL blasticidin (Invivogen, cat #ant-bl-1). The cells were maintained in a humidified atmosphere containing 5% CO₂ at 37°C. Once the cells reached approximately 90% confluence in 75 cm² flasks, they were trypsinised and seeded into black-walled 96-well microplates (Corning Incorporated, Costar, REF# 3603). The plating medium was L-15 (Gibco, REF #11150-059) supplemented with 1% FBS, 1% P/S, and 15 mM glucose, with 80 μL added per well. To induce CB_1_ and CB_2_ receptor expression, 10 μL of tetracycline in L-15 was added to each well to reach final concentrations of 5 ng/mL or 100 ng/mL. The cells were incubated overnight (up to a maximum of 24 hours) in humidified room air at 37°C. For experiments involving pertussis toxin (PTX) treatment (Hello Bio, HB47929), a final concentration of 100 ng/mL PTX was added to the L-15 cell suspension.

### Membrane potential assay

In this assay, a decrease in fluorescence indicates cellular hyperpolarisation. Changes in cell membrane potential were measured in duplicate using the FLIPR Membrane Potential Assay Kit (blue, Molecular Devices, #R8034) and the FlexStation 3 Microplate Reader (Molecular Devices), as described in [21].

The membrane potential dye was diluted to 50% of the manufacturer’s recommended concentration using modified Hanks’ Buffered Saline Solution (HBSS), which contained (in mM): NaCl 145, CaCl₂ 1.26, MgCl₂ 0.493, HEPES 22, Na₂HPO₄ 0.338, NaHCO₃ 4.17, KH₂PO₄ 0.441, MgSO₄ 0.407, and glucose at 1 mg/mL, with the pH adjusted to 7.4 and an osmolarity of 315 ± 15 mOsmol. A volume of 90 μL of the diluted dye was added to each well and incubated for 1 hour at 37°C before testing. To maximize the solubility of the compounds, working solutions were prepared in HBSS with 3% DMSO (Sigma-Aldrich, cat # D2650). Compounds were subsequently added at a volume of 44 μL to achieve a final volume of 224 μL, with the working solutions prepared at 5× the desired final concentration. Fluorescence was recorded at 2-second intervals throughout the experiment, comprising an initial 60-second baseline period followed by 5 minutes of recording after compound addition. Cells were excited at a wavelength of 530 nm, and fluorescence was measured at 565 nm.

### Drugs and reagents

All stock solutions were prepared in DMSO at a concentration of 10 or 30 mM and stored at −30°C or −80°C. Freshly thawed aliquots were used for each experiment and diluted in HBSS containing 0.1% bovine serum albumin (BSA) (Sigma-Aldrich, #A7030) and 3% DMSO. A final concentration of 0.3% was present in single-addition and 0.6% DMSO in double-addition experiments. Due to the limited solubility of fatty acids and their derivatives, the highest concentration tested was 30 μM. EPA, DHA, γ-LA, their endocannabinoid-related derivatives, and glycerol conjugates, as well as CP55940, Rimonabant and AM-630 were obtained from Cayman Chemical. The 9:3:1 ratio was prepared by combining 9% EPA, 3% DHA, and 1% γ-LA dissolved in DMSO, resulting in a final highest concentration of 30:10:3 μM (43 µM). This study investigated the effects of this specific 9:3:1 ratio of EPA, DHA, and γ-LA, which mirrors the composition found in some commercially available PUFAs. The ratio was selected based on the higher prevalence of EPA compared to γ-LA in these supplements. All cell culture reagents that were not mentioned previously were obtained from Merck or Life Technologies (Mulgrave, Victoria, Australia). Somatostatin-14 (SRIF-14) was supplied by Auspep (#2076).

### Data analysis

The response to agonists was expressed as a percentage change from the average baseline measurement taken one minute before drug addition. Fluorescence changes caused by the addition of control (0.3% to 0.6% DMSO final concentration for all compounds) were subtracted before normalising to the baseline. Concentration-response curves (CRC), E_max_, EC_50_ values, and Hill slopes were determined using either a three-parameter or four-parameter logistic equation in GraphPad Prism (San Diego, CA). We analysed CRCs using a four-parameter logistic model when a clear maximal plateau was not achieved within the tested concentration range, allowing estimation of response parameters without constraining maximal efficacy. CRCs were also analysed using the Black and Leff operational model of agonism [22] to estimate the operational efficacy parameter τ for each compound. Results are presented as the mean ± standard error of the mean (SEM) from at least six independent experiments conducted in duplicate unless otherwise specified. CRCs for CP55940 were performed daily as a positive control for comparative analysis. For the PTX experiments, the zero point of the assay was determined by subtracting the fluorescence response of one vehicle-treated trace from that of a second vehicle-treated trace obtained under the same experimental conditions. This provided an estimate of the inherent variability in fluorescence measurements in the absence of an active compound and was used as the reference point for interpreting compound-induced changes in fluorescence. All statistical analyses were performed using GraphPad Prism software. Where appropriate, unpaired Student’s t-tests were used to compare responses to individual compounds under different conditions. One-way ANOVA followed by Dunnett’s multiple comparisons test was also used to assess differences in responses elicited by multiple compounds. A p-value < 0.05 was considered statistically significant.

## RESULTS

### Receptor-specific activities of PUFAs and their metabolites

PUFAs and their metabolites were tested at 30 µM in empty vector AtT-20 Flp-In T-REx (AtT-20 EV) cells and AtT-20 Flp-In T-REx cells expressing CB_1_ (AtT-20 CB_1_) or CB_2_ (AtT-20 CB_2_) receptors following induction with 100 ng/ml tetracycline to determine whether the responses were dependent on CB_1_ or CB_2_ receptor expression (Table 1). In AtT-20 EV cells, PUFAs and their metabolites induced hyperpolarisation that differed significantly from the vehicle control, whereas CP55940-induced hyperpolarisation did not differ significantly from the vehicle control. To confirm that the lack of response to CP55940 was not due to a general insensitivity of the assay, SRIF-14, which acts at endogenous somatostatin receptors, was tested in AtT-20 EV cells and elicited a robust hyperpolarising response, confirming the ability of the assay to detect receptor-mediated responses (Table 1; Supplementary figure 1).

**Table 1:** The response of PUFAs and their endocannabinoid-related metabolites in AtT-20 EV, CB_1_- and CB_2_-expressing cells at 30 µM.

| **Drugs** | **Mean ± SEM** |  |  |
|  | **EV** | **CB<sub>1</sub>** | **CB<sub>2</sub>** |
|---|---|---|---|
| EPA | 14 ± 1<sup>#</sup> | 23 ± 3 | 19 ± 2 |
| DHA | 6 ± 1<sup>#</sup> | 13 ± 3 | 6 ± 1 |
| γ-LA | 19 ± 1<sup>#</sup> | 25 ± 3 | 22 ± 2 |
| 9:3:1 | 14 ± 1<sup>#</sup> | 16 ± 4 | 10 ± 2 |
| EPEA | 4 ± 2<sup>#</sup> | 10 ± 2 | 6 ± 1 |
| DHEA | 8 ± 2<sup>#</sup> | **17 ± 2\*** | 11 ± 2 |
| γ-LEA | 15 ± 1<sup>#</sup> | 20 ± 3 | 16 ± 2 |
| AEA | 9 ± 1<sup>#</sup> | **32 ± 3\*** | 11 ± 2 |
| 2-AG | 4 ± 1<sup>#</sup> | **38 ± 3\*** | **22 ± 2\*** |
| 2-AG ether | 5 ± 1<sup>#</sup> | **33 ± 3\*** | **13 ± 1\*** |
| 2-LG | 5 ± 1<sup>#</sup> | 15 ± 4 | 7 ± 1 |
| CP55940 (100 nM) | 3 ± 0.5 | **34 ± 2\*** | **23 ± 2\*** |
| SRIF-14 (100 nM) | 32 ± 1 | - | - |

In AtT-20 Flp-In T-REx cells expressing CB_1_ or CB_2_ receptors, CP55940, 2-AG, and 2-AG ether produced significantly greater responses than in AtT-20 EV cells. AEA and DHEA showed enhanced responses only in CB_1_-expressing cells (Table 1). In contrast, EPA, DHA, γ-LA, the 9:3:1 ratio, EPEA, γ-LEA, and 2-LG did not produce responses that differed significantly between CB_1_- or CB_2_-expressing cells and EV cells (Table 1), suggesting that their effects were not selectively mediated through CB_1_ or CB_2_ receptors.

### Concentration-response profiles of PUFAs and their metabolites in AtT-20 CB_1_- and CB_2_-expressing cells

In CB_1_-expressing cells with 100 ng/ml tetracycline induction, CP55940, a non-selective CB_1_ and CB_2_ receptor agonist, produced a concentration-dependent decrease in fluorescence with a *p*EC_50_ of 7.86 ± 0.09 and E_max_ of 29.5 ± 2.6% (Figure 1, Table 2). Similarly, the endogenous cannabinoids AEA, 2-AG and 2-AG ether induced maximum fluorescence changes with higher potency than the other tested PUFAs and their metabolites (Figure 1, Table 2). EPA and γ-LA similarly produced concentration-dependent fluorescence responses. In contrast, DHA, the 9:3:1 ratio, DHEA, γ-LEA and 2-LG produced relatively small fluorescence changes, whereas EPEA did not produce a clear concentration-dependent response (Figure 1, Table S1).

**Figure 1:**
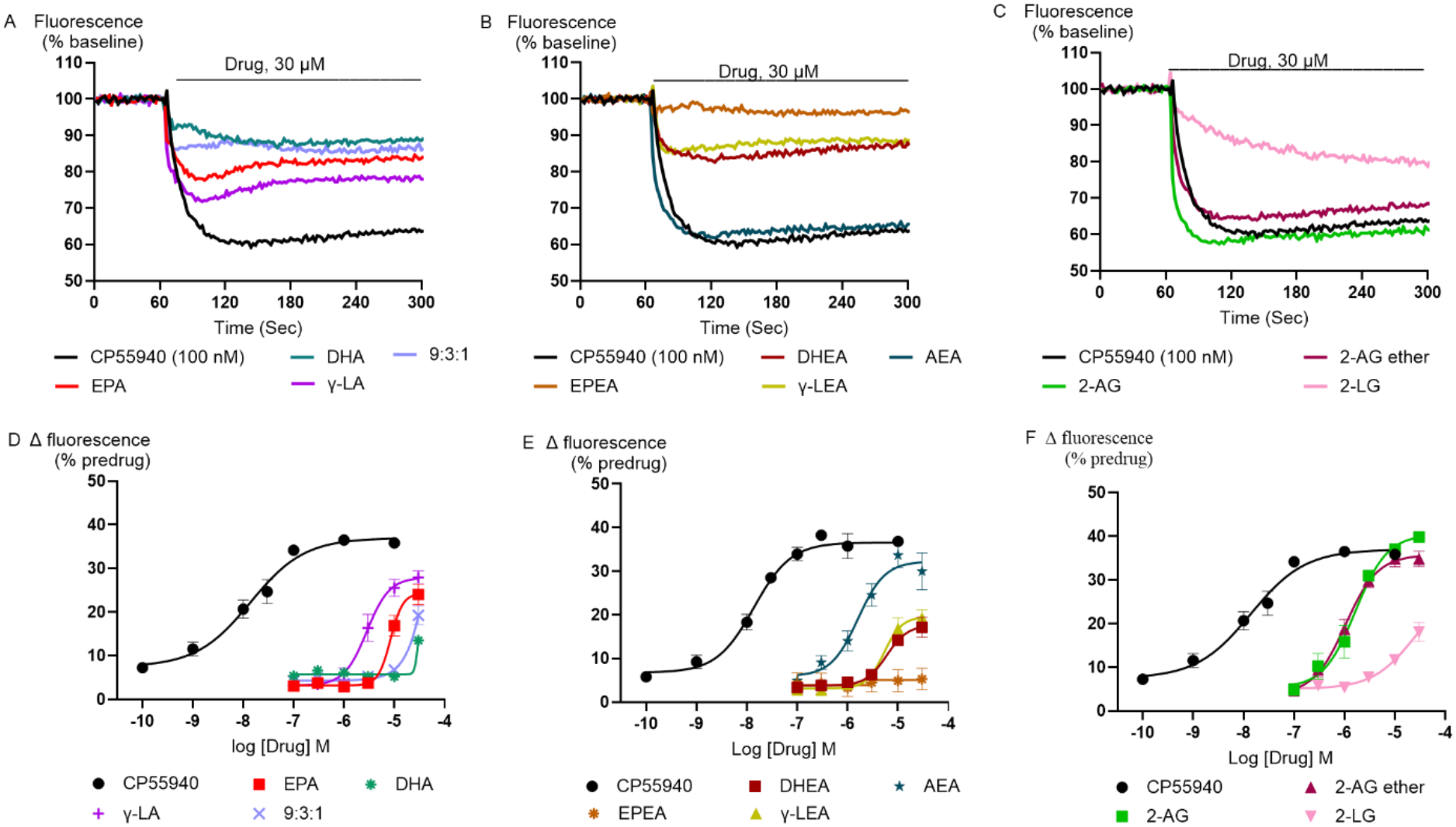
Representative traces of PUFAs and their endocannabinoid-related metabolites at 30 µM (A, B and C) and concentration-response curves (CRCs) for PUFAs, their endocannabinoid-related metabolites and CP55940 (D, E and F) in AtT-20 CB_1_ cells. In A), B) and C), drugs were added for the duration of the bar. The CRCs were fitted using a four-parameter logistic equation; each data point represents the mean ± SEM from at least 6 independent experiments conducted in duplicate.

**Table 2:** Concentration-response parameters for the response of PUFAs and their endocannabinoid-related metabolites in AtT-20 CB_1_- and CB_2_-expressing cells.

| **Drugs** | **E<sub>max</sub> ± SEM** |  | ***p*EC<sub>50</sub> + SEM** |  |
|  | **CB<sub>1</sub>** | **CB<sub>2</sub>** | **CB<sub>1</sub>** | **CB<sub>2</sub>** |
|---|---|---|---|---|
| **DHEA** | 13.86 ± 1.76 | - | 5.22 ± 0.1 | - |
| **AEA** | 26.36 ± 4.15 | 11.81 ± 1.26 | 5.79 ± 0.13 | 5.14 ± 0.3 |
| **2-AG** | 35.08 ± 5.29 | 27.55 ± 2.61 | 6.29 ± 0.47 | 5.79 ± 0.11 |
| **2-AG ether** | 31.95 ± 3.58 | 18.37 ± 1.31 | 5.98 ± 0.09 | 5.91 ± 0.13 |
| **CP55940** | 29.51± 2.62 | 28.72 ± 1.38 | 7.86 ± 0.09 | 7.47 ± 1.58 |

“-” indicates that the data are presented in Supplementary Table 1. AtT-20 Flp-In T-REx cells expressing CB<sub>1</sub> or CB<sub>2</sub> receptors were induced with 100 ng/mL tetracycline. Each data point represents the mean ± SEM from at least 6 independent experiments conducted in duplicate.

In CB_2_-expressing cells with 100 ng/ml tetracycline induction, CP55940 induced a concentration-dependent reduction in fluorescence, with a *p*EC_50_ of 7.47 ± 1.58 and an E_max_ of 28.72 ± 1.38% (Table 2). AEA, 2-AG, and 2-AG ether also triggered higher fluorescence changes than other tested PUFAs and their metabolites (Table 2). However, the other tested PUFAs and their metabolites (EPA, γ-LA, DHEA and γ-LEA) produced smaller fluorescence changes (Table S1).

### Efficacy of PUFAs and their metabolites on CB_1_ receptors

To assess ligand efficacy, concentration-response curves (CRCs) were generated in AtT-20 CB_1_ cells under two tetracycline induction conditions (5 ng/ml and 100 ng/ml) to produce low and high CB_1_ receptor surface expression, respectively. CRCs were fitted to the operational model of agonism to derive operational efficacy (τ) values. AEA, 2-AG, 2-AG ether, DHEA, and the reference agonist CP55940 exhibited significantly different maximal responses (E_max_) between the two induction conditions (after incubation in 5 ng/ml or 100 ng/ml tetracycline induction) (Figure 2; Table 3), whereas the remaining tested compounds showed no significant differences (supplementary Figure 2; Table S2). Analysis of τ values showed a consistent efficacy ranking across both tetracycline concentrations, with CP55940 being the most efficacious, followed by 2-AG and 2-AG ether, AEA, and DHEA (CP55940 > 2-AG ≈ 2-AG ether > AEA > DHEA; Table 4).

**Figure 2:**
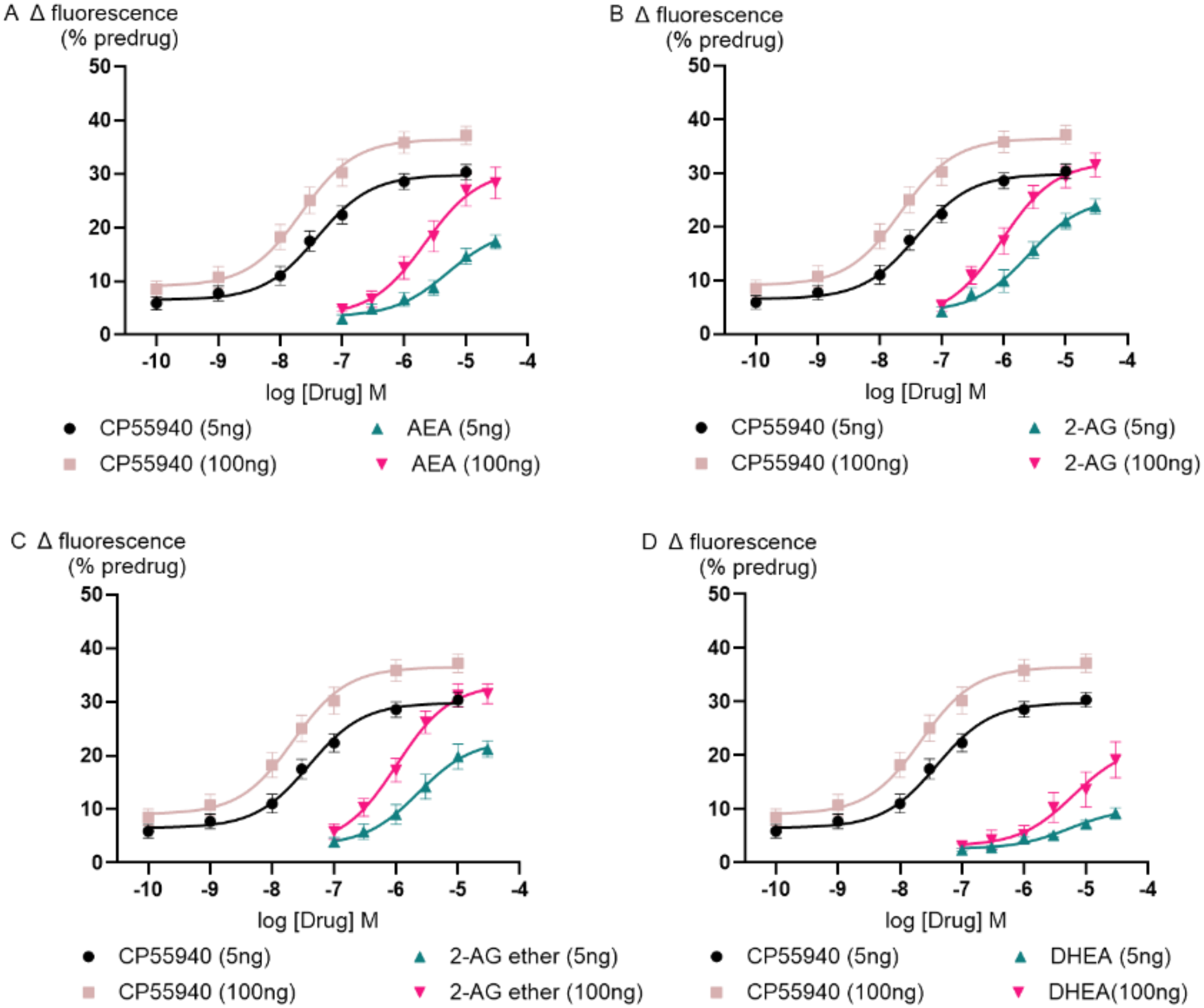
Concentration-response curves for PUFA-endocannabinoid-related metabolites at two different concentrations of tetracycline induction in AtT-20 CB_1_ cells. The CRCs were fitted using a three-parameter logistic equation; each data point represents the mean ± SEM from at least 6 independent experiments conducted in duplicate.

**Table 3:**
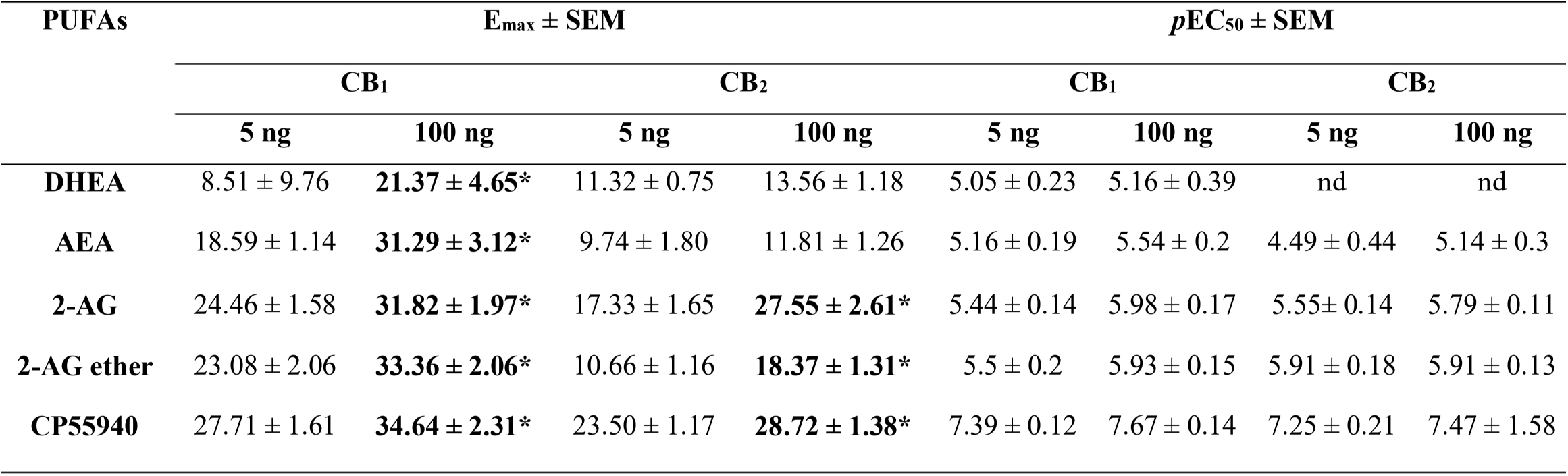
Responses of PUFAs and related endocannabinoid metabolites in AtT-20 cells expressing CB1 or CB2 receptors at varying levels of cell surface expression.

| **PUFAs** | **E<sub>max</sub> ± SEM** |  |  |  | ***p*EC<sub>50</sub> ± SEM** |  |  |  |
|  | **CB<sub>1</sub>** |  | **CB<sub>2</sub>** |  | **CB<sub>1</sub>** |  | **CB<sub>2</sub>** |  |
|  | **5 ng** | **100 ng** | **5 ng** | **100 ng** | **5 ng** | **100 ng** | **5 ng** | **100 ng** |
|---|---|---|---|---|---|---|---|---|
| **DHEA** | 8.51 ± 9.76 | **21.37 ± 4.65\*** | 11.32 ± 0.75 | 13.56 ± 1.18 | 5.05 ± 0.23 | 5.16 ± 0.39 | nd | nd |
| **AEA** | 18.59 ± 1.14 | **31.29 ± 3.12\*** | 9.74 ± 1.80 | 11.81 ± 1.26 | 5.16 ± 0.19 | 5.54 ± 0.2 | 4.49 ± 0.44 | 5.14 ± 0.3 |
| **2-AG** | 24.46 ± 1.58 | **31.82 ± 1.97\*** | 17.33 ± 1.65 | **27.55 ± 2.61\*** | 5.44 ± 0.14 | 5.98 ± 0.17 | 5.55± 0.14 | 5.79 ± 0.11 |
| **2-AG ether** | 23.08 ± 2.06 | **33.36 ± 2.06\*** | 10.66 ± 1.16 | **18.37 ± 1.31\*** | 5.5 ± 0.2 | 5.93 ± 0.15 | 5.91 ± 0.18 | 5.91 ± 0.13 |
| **CP55940** | 27.71 ± 1.61 | **34.64 ± 2.31\*** | 23.50 ± 1.17 | **28.72 ± 1.38\*** | 7.39 ± 0.12 | 7.67 ± 0.14 | 7.25 ± 0.21 | 7.47 ± 1.58 |

**Table 4:** Operational efficacy (τ) of PUFA metabolites at 5 ng/ml and 100 ng/ml tetracycline induction on AtT-20 CB_1_- and CB_2_-expressing cells.

| PUFAs | CB1 |  |  | CB2 |  |  |
|  | τ (5ng) | τ (100ng) | pKA | τ (5ng) | τ (100ng) | pKA |
|---|---|---|---|---|---|---|
| DHEA | 0.47± 0.1 | **1.8 ± 0.8\*** | 4.82 ± 0.56 | - | - | - |
| AEA | 1.3± 0.1 | **5.5 ± 1.9\*** | 5.23 ± 0.15 | - | - | - |
| 2-AG ether | 2.3 ± 0.5 | **9.0 ± 1.9\*** | 5.27 ± 0.12 | 0.63 ± 0.1 | **1.38 ± 0.2\*** | 5.93 ± 0.17 |
| 2-AG | 2.85 ± 0.7 | **7.73 ± 1.9\*** | 5.25 ± 0.9 | 1.9 ± 1.4 | **5.72 ± 1.5\*** | 5.36 ± 0.16 |
| CP55940 | 5.43 ± 1.4 | **15.41 ± 2.0\*** | 6.91 ± 1.8 | 5.45 ± 1.1 | **15.33 ± 2.7\*** | 7.14 ± 0.29 |

“\*” indicates a statistically significant difference (p < 0.05) compared to the two tetracycline induction concentrations.

### Efficacy of PUFAs and their metabolites on CB_2_ receptors

We conducted a similar efficacy assessment in CB_2_-expressing cells using two tetracycline induction levels (5 ng/ml and 100 ng/ml) to examine the effects of AEA, 2-AG, 2-AG, EPA, γ-LA, DHEA, and γ-LEA. The results indicated that CP55940, AEA, 2-AG, and 2-AG ether exhibited significant differences in efficacy between the two induced conditions (Figure 3; Table 3), while the others did not (Supplementary Figure 3; Table S3). Operational efficacy (τ) values ranked CP55940 as the most efficacious ligand, followed by 2-AG and 2-AG ether (Table 4).

**Figure 3.**
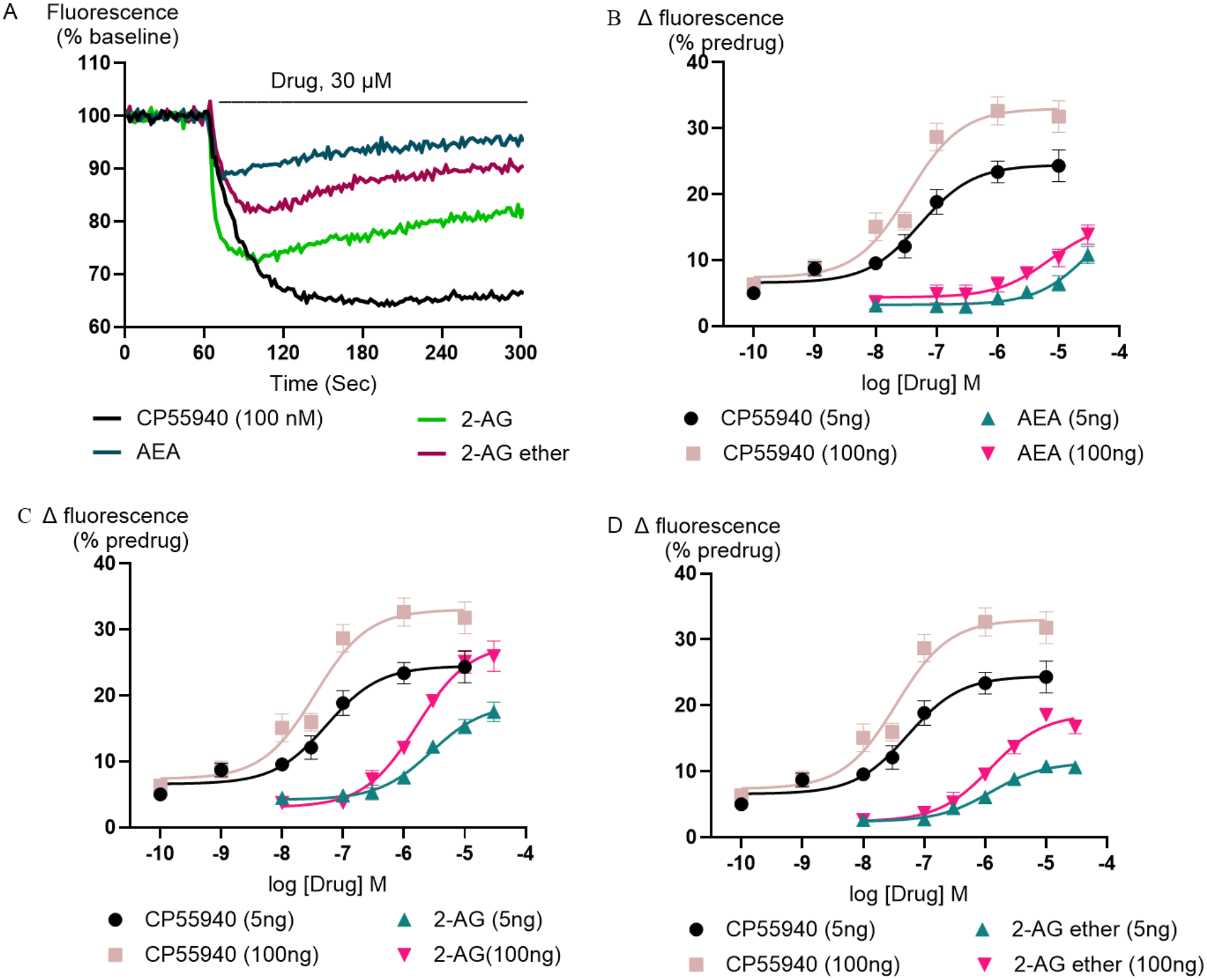
Representative traces of PUFAs and their endocannabinoid-related metabolites at 30 µM (A), and concentration-response curves (CRCs) for endocannabinoid-related metabolites and CP55940 (B, C, and D) at two different concentrations of tetracycline induction in AtT-20 CB_2_ cells. In A), drugs were added for the duration of the bar. The CRCs were fitted using a three-parameter logistic equation; each data point represents the mean ± SEM from at least 6 independent experiments conducted in duplicate.

### Involvement of Gi/o Signalling in PUFA-Induced Hyperpolarisation on AtT-20 CB_1_- and CB_2_-expressing cells

To further explore the mechanisms underlying PUFA-induced hyperpolarisation, we tested the involvement of Gi/o signalling using PTX. AtT-20 CB_1_- and CB_2_-expressing cells were incubated overnight with or without 100 ng/mL PTX, and responses to PUFAs and their metabolites at 30 µM were assessed. In CB_1_-expressing cells, PTX pretreatment significantly inhibited the responses to CP55940, EPA, DHEA, AEA, 2-AG, and 2-AG ether (Figure 4A) but not to the other tested ligands (Supplementary Figure 4A). In CB_2_-expressing cells, PTX pretreatment significantly inhibited responses to CP55940, 2-AG, and 2-AG ether (Figure 4B), but not to the other tested ligands (Supplementary Figure 4B).

**Figure 4:**
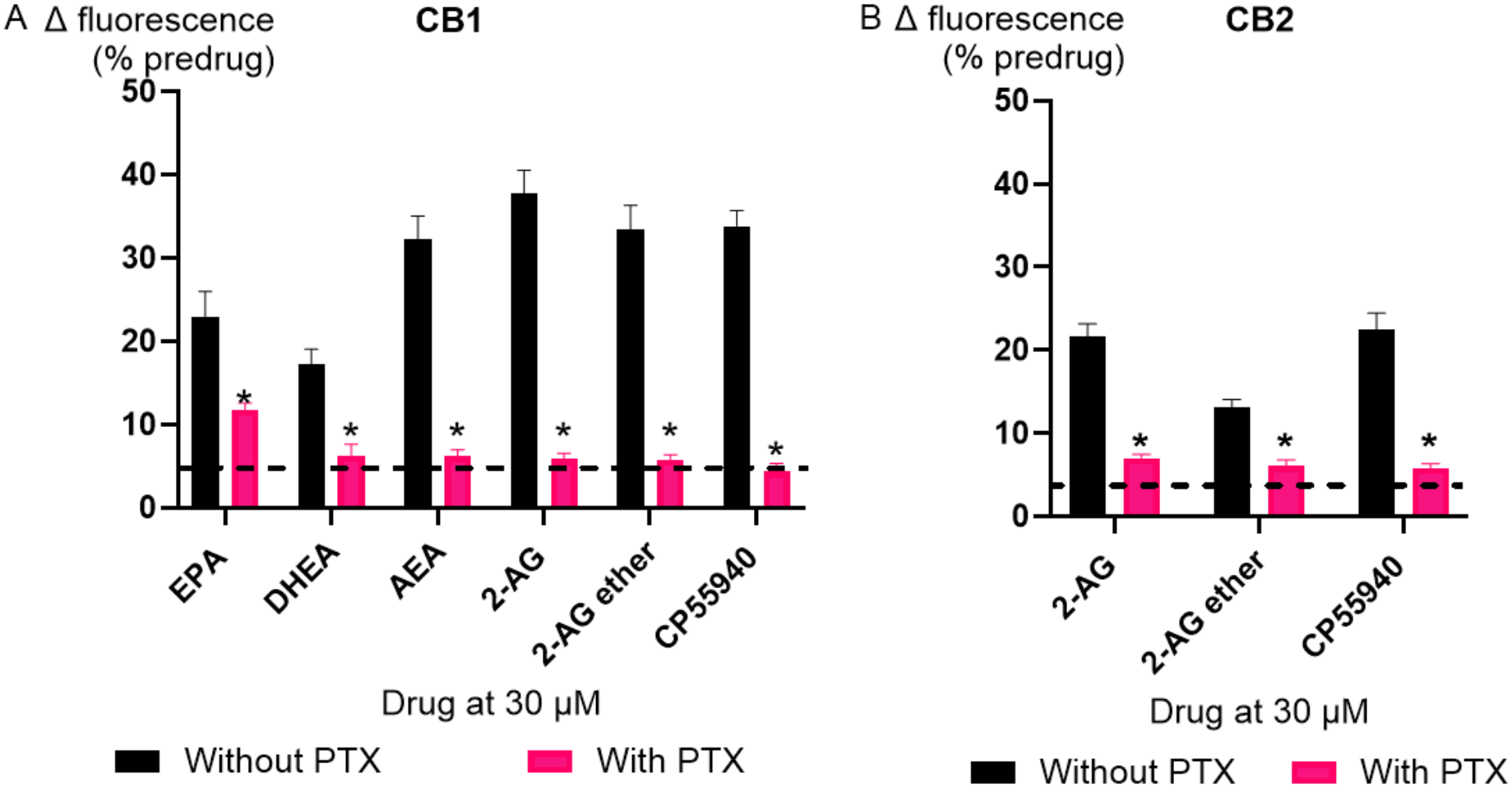
Effects of PUFAs, their metabolites (30 μM), and CP55940 (100 nM) on AtT-20 CB_1_ (A) and CB_2_ (B) cells, with or without PTX (100 ng/ml) pre-incubation for 24 hours. Data are presented as mean ± SEM (n = 6). * p < 0.05, significant difference as indicated (One-way ANOVA, multiple comparisons). The dotted line represents inherent minimum variance (the zero point of the assay), calculated by subtracting two vehicle traces in each experiment.

In the above-mentioned experiment, we observed that EPA induces hyperpolarisation in CB_1_-expressing cells in a PTX-sensitive manner, whereas in CB_2_-expressing cells, the effect is PTX-insensitive. To further characterise these observations, we conducted additional experiments using the CB_1_ antagonist Rimonabant and the CB_2_ antagonist AM-630 in AtT20-CB_1_ and CB_2_ cells, respectively. Antagonists were applied for 15 minutes before agonist addition, with continued presence during agonist exposure. The results showed that the responses to both CP55940 and EPA were significantly reduced (p < 0.05) following receptor blockade with these antagonists (Figure 5).

**Figure 5:**
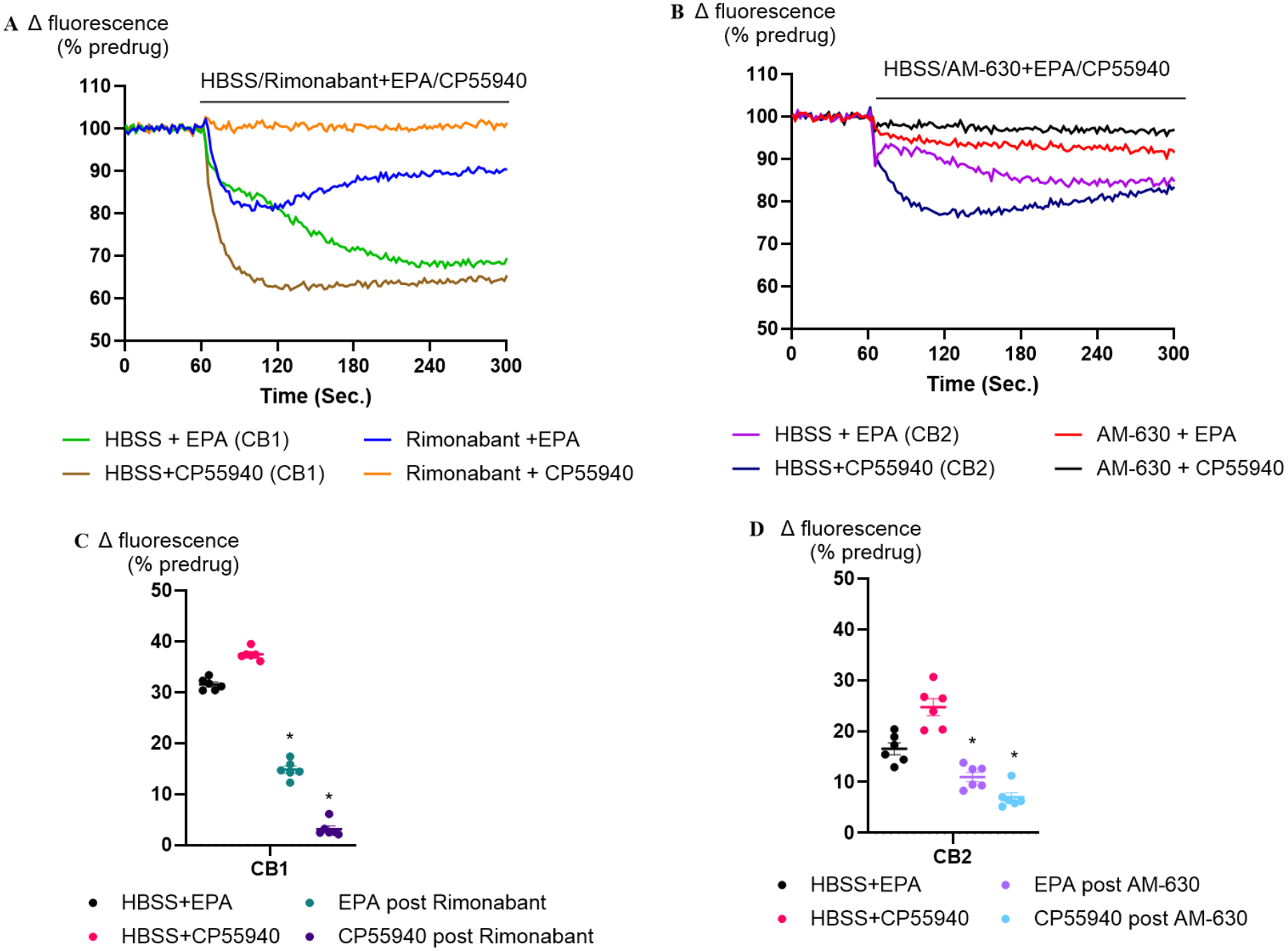
Traces (A and B) and effects of EPA (30 μM) and CP55940 (100 nM) (C and D) in At-T20 Flp-In T-REx CB_1_- and CB_2_-expressing cells with pre-incubation of Rimonabant (3μM) and AM-630 (3μM) for 15 minutes of pre-treatment and 5 minutes of post-treatment (the post-treatment is indicated for the duration of the bar). *p < 0.05, significant difference as indicated (unpaired Student’s t-test).

### Antagonist activities of PUFAs and their metabolites on AtT20-CB1 and CB2-expressing cells

To assess whether PUFAs and related compounds acted as antagonists at CB_1_ or CB_2_ receptors, AtT-20 CB_1_ and AtT-20 CB_2_ cells were pretreated with 10 µM of each compound before stimulation with a sub-maximally effective concentration of CP55940. In CB_1_ cells, the CB_1_ antagonist Rimonabant (3 µM) inhibited the response to CP55940 (300 nM), whereas none of the tested PUFAs or metabolites affected the CP55940 response (Figure 6A and C). Similarly, in CB_2_-expressing cells, the CB_2_ antagonist AM-630 (3 µM) inhibited the response to CP55940 (100 nM), while pretreatment with PUFAs and their metabolites did not alter the CP55940 response (Figure 6B and D).

**Figure 6:**
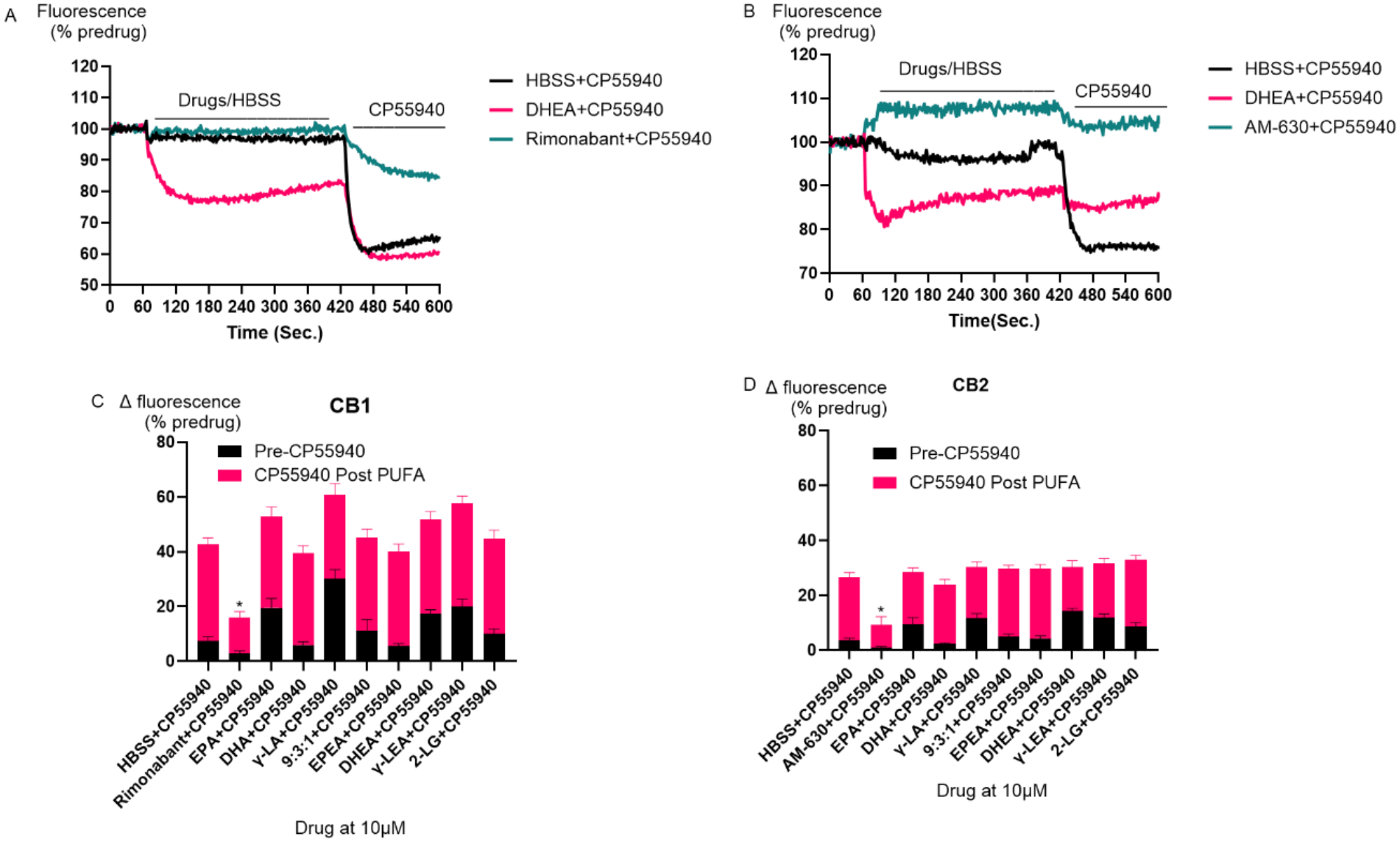
Effects of pre-incubation of PUFAs and their metabolites on CP55940 responses in AtT-20 CB_1_- and CB_2_-expressing cells. Representative traces of the response to PUFAs and their endocannabinoid-related metabolites in CB_1_ (A) and CB_2_ (B)- expressing AtT-20 cells. (C) In CB_1_-expressing cells, PUFAs and their metabolites (10 µM) or the CB_1_ antagonist Rimonabant (3 µM) were preincubated for 5 minutes before adding CP55940 (300 nM). PUFAs and their metabolites did not inhibit the CP55940 response, while Rimonabant significantly reduced it (p < 0.05). (D) In CB_2_-expressing cells, 5 minutes of preincubation with PUFAs and their metabolites (10 µM) or the CB_2_ antagonist AM-630 (3 µM) was followed by CP55940 (100 nM). PUFAs and their metabolites did not alter the CP55940 response, whereas AM-630 significantly inhibited it (p < 0.05). Fluorescence changes are expressed as a percentage of the pre-drug baseline, with the black box representing the response to the first drug and the red box showing the subsequent CP55940 response. Data are presented as mean ± SEM (n = 6).

### Effect of DHA Pretreatment on CB_1_ Receptor Responses to Cannabinoid related Ligands

We also investigated whether more prolonged DHA pretreatment could influence CB_1_ receptor responses to cannabinoid ligands. DHA was selected because it is one of the most abundant PUFAs in the brain and, unlike EPA and γ-LA, did not produce a significant response when applied alone under our experimental conditions. Although DHA did not directly activate CB_1_, prior exposure could potentially modify receptor responsiveness by producing rapid changes in the cellular or membrane environment surrounding CB_1_ or, with longer exposure, through its conversion into bioactive lipid metabolites. To observe these possibilities, cells were pre-incubated with 10 μM DHA for either 5 minutes or 1 hour before stimulation with cannabinoid ligands, with the shorter exposure used to assess rapid effects and the longer exposure to allow sufficient time for potential metabolic changes.

DHEA, AEA, 2-AG, and 2-AG ether were tested at 1, 10, and 30 μM. The synthetic cannabinoid agonist CP55940 was tested at 10 nM, 100 nM, and 1 μM, while the phytocannabinoid THC was tested at 1 and 10 μM. DHA pretreatment did not significantly alter CB_1_-mediated responses to any of the PUFA-derived ligands (Figure 7; A-H), CP55940 (Figure 8; A and B), or THC (Figure 8; C and D), following either 5 minutes or 1 hour of pretreatment. Thus, under the conditions tested, neither short- nor longer-term DHA exposure altered CB_1_ receptor responsiveness to the cannabinoid ligands examined.

**Figure 7:**
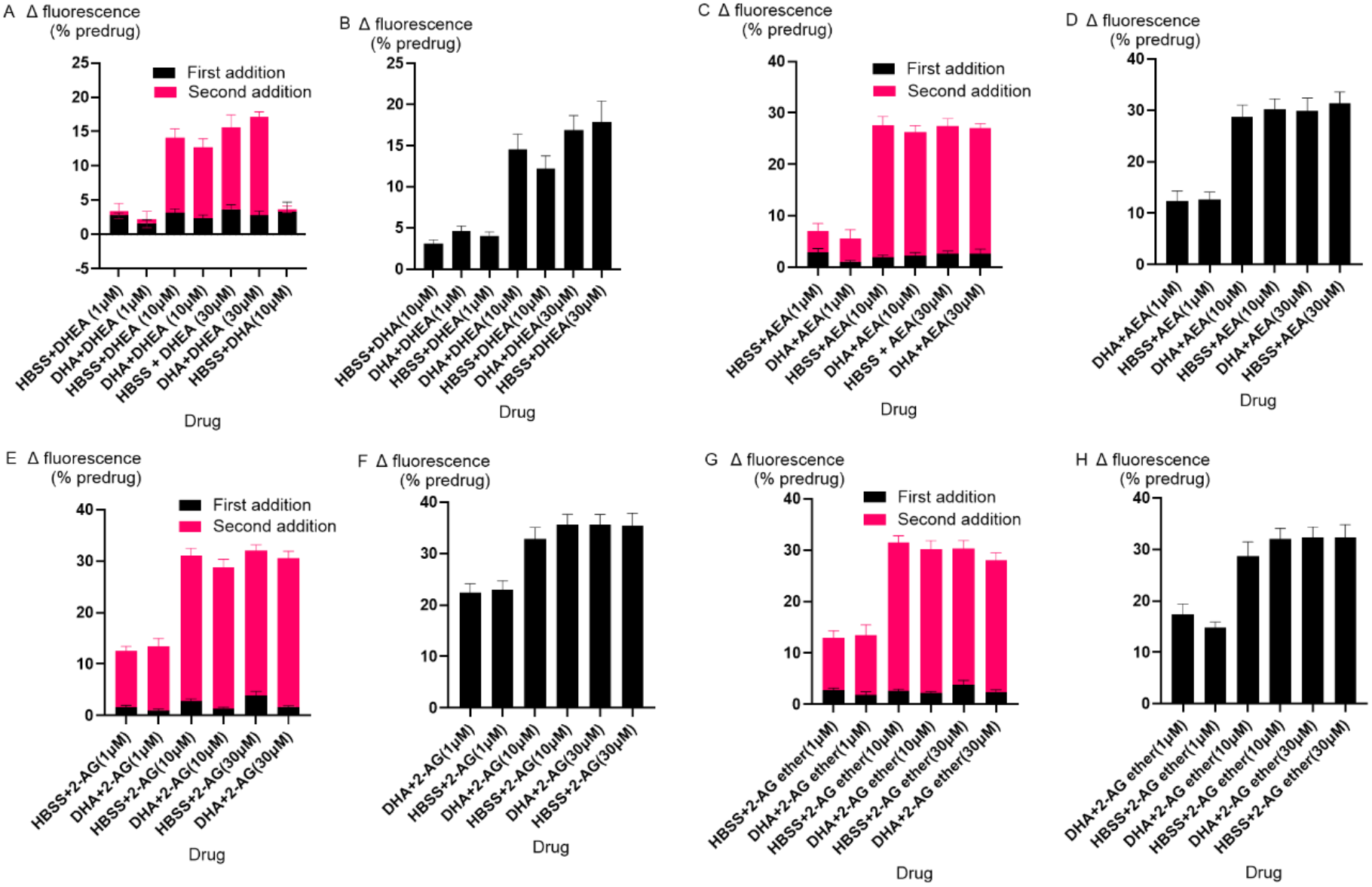
Effects of prior application of DHA on PUFA metabolite responses in AtT-20 CB_1_-expressing cells. DHA (10 µM) were preincubated for 5 minutes (A, C, E, and G) and 1 hour (B, D, F and H) before adding PUFA metabolites at 1, 10 and 30 µM. Fluorescence changes are expressed as a percentage of the pre-drug baseline, with a black box representing the response to the first drug and a red box showing the subsequent PUFA metabolite response (A, C, E and G). Data are presented as mean ± SEM (n = 6).

**Figure 8:**
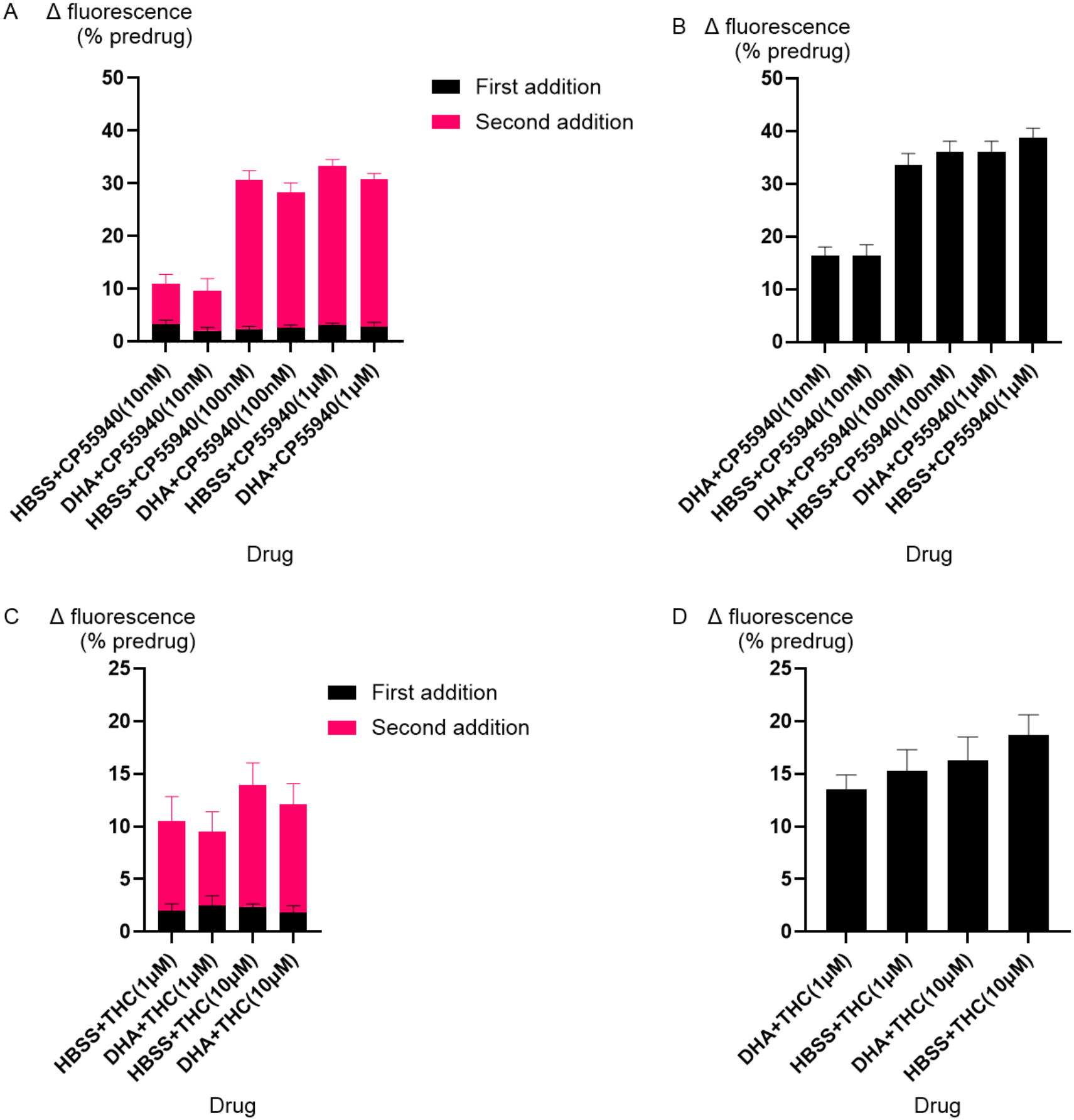
Effects of prior application of DHA on Synthetic (A and B) or phytocannabinoid (C and D) responses in AtT-20 CB_1_-expressing cells. DHA (10 µM) was preincubated for 5 minutes (A and C) and 1 hour (B and D) before adding PUFA metabolites at different concentrations. Fluorescence changes are expressed as a percentage of the pre-drug baseline, with the black box representing the response to the first drug and the red box showing the subsequent Synthetic and phytocannabinoid response (A and C). Data are presented as mean ± SEM (n = 6).

## DISCUSSION

Our study explored the activity of PUFAs and their metabolites on CB_1_ and CB_2_ receptors expressed in AtT-20 Flp-In T-REx cells. The findings provide critical insights into the receptor-specific effects of these ligands and their signalling mechanisms, contributing to the growing understanding of PUFA-mediated modulation in cannabinoid receptor biology. We observed distinct activity patterns among different PUFAs and their metabolites, shedding light on their roles in cellular signalling pathways and their potential to influence cannabinoid receptor-mediated responses.

### Endocannabinoid Activation of CB_1_ and CB_2_ Receptors

The endogenous cannabinoids AEA, 2-AG and 2-AG ether produced concentration-dependent responses in CB_1_- and CB_2_-expressing cells, consistent with their established cannabinoid receptor agonist activity [9–11, 17]. These compounds provided reference responses for evaluating the effects of the tested PUFAs and their metabolites. However, the responses observed with several PUFAs and their metabolites differed from those of the endogenous cannabinoids, highlighting differences in their functional effects in the present experimental system.

### DHEA is a CB_1_ Agonist, while other PUFAs and Their Metabolites do not activate CB_1_/CB_2_ receptors

Several PUFAs and their metabolites, including EPA, DHA, γ-LA, their 9:3:1 mixture, and most of their derivatives (EPEA, DHEA, γ-LEA and 2-LG), showed no detectable activation of CB_1_ or CB_2_ receptors, as indicated by the absence of significant changes in fluorescence. These findings suggest that, under the experimental conditions used in this study, these compounds do not activate cannabinoid receptors in the same manner as classical endocannabinoids. Although previous studies have suggested that certain PUFAs, particularly DHA, may modulate cannabinoid receptor activity either directly or through their bioactive metabolites [18], our results indicate that EPA, DHA, γ-LA, their 9:3:1 ratio, and most of their derivatives did not produce detectable responses in CB_1_- and CB_2_-expressing AtT-20 cells. An exception was the DHA-derived metabolite DHEA, which activated CB_1_ receptors with a relatively modest maximal response. The magnitude of this response was broadly comparable to the relatively modest CB_1_ response reported for Δ⁹-THC in AtT20-CB_1_ cells. However, direct comparison of efficacy between studies should be interpreted cautiously because of differences in response normalisation [23].

The relatively modest CB_1_ response to DHEA observed in the present study is consistent with previous reports of CB_1_ activity, although the potency of the response differed between experimental systems. Brown et al. (2010) reported concentration-dependent activation of CB_1_ by DHEA in mouse whole-brain membranes using a [³⁵S]GTPγS assay, with an EC_50_ of 50 nM and an E_max_ of 26.5% [18]. In the present membrane-potential assay, DHEA produced a pEC_50_ of 5.22 ± 0.10, corresponding to an EC_50_ of approximately 6.0 µM, with an E_max_ of 13.86 ± 1.76%. Thus, DHEA produced a measurable CB_1_ response in both studies, although its apparent potency differed between the two experimental systems. Direct comparison of the E_max_ values is less appropriate because the studies used different functional assays and experimental systems. Brown et al. (2010) did not report comparable CB_1_ concentration-response data for AEA, 2-AG or CP55940, so quantitative comparison of these reference agonists between the two studies is not possible. The difference in apparent DHEA potency may reflect differences in receptor expression, membrane or cellular context, and the functional assay used, each of which can influence the observed activity of a ligand.

More recently, Abdallah et al. (2026) provided further evidence for the activity of the omega-3 ethanolamides DHEA and EPEA at cannabinoid receptors using BRET-based assays in stable HEK-293 cells expressing CB_1_ and human CB_2_ Receptors. Under basal conditions, both receptors showed constitutive association with Gαi and β-arrestin. DHEA and EPEA increased CB_1_-Gαi association in a concentration-dependent manner across the concentration range tested (10 nM-200 µM), and both ligands also increased CB_1_-β-arrestin association. A similar pattern was observed for CB_2_-Gαi coupling; however, DHEA did not significantly increase CB_2_-β-arrestin association, whereas EPEA produced a significant effect only at 100 µM. ERK1/2 phosphorylation was also fully PTX-sensitive in CB_1_-expressing cells, whereas the response at CB_2_ was only partially PTX-sensitive. Together, these findings indicate that DHEA and EPEA produced more consistent responses across the Gαi, β-arrestin and ERK pathways at CB_1_ than at the CB_2_ receptor, although both ligands clearly engaged CB_2_ receptor Gαi signalling [19]. This is broadly consistent with the present finding that DHEA produced a measurable response at CB_1_ but no detectable response at CB_2_. In contrast, EPEA produced no detectable response at either CB_1_ or CB_2_ in the present membrane-potential assay, differing from the receptor-associated signalling reported by Abdallah et al. (2026). These differences may partly reflect the different experimental systems and functional readouts used. The BRET assays measured relatively proximal receptor-associated signalling events, including Gαi association and β-arrestin recruitment, whereas the membrane-potential assay used in the present study measures a downstream functional response that depends on receptor coupling to cellular ion-channel mechanisms. Differences in receptor expression, receptor-effector coupling and the efficiency with which receptor activation is translated into the measured downstream response could therefore contribute to the different activity profiles observed for DHEA and EPEA. The greater effect of DHEA on Gαi association than β-arrestin recruitment at CB_2_ receptor indicates that its responses differed between signalling pathways, but this difference alone does not establish lower efficacy or partial agonism. Importantly, the present study extends these findings by directly quantifying the operational efficacy (τ) of DHEA at CB_1_ and allowing this parameter to be compared with established CB_1_ agonists within the same functional assay. This provides a quantitative assessment of functional efficacy that complements the receptor-associated signalling and internalisation measurements reported by Abdallah et al. (2026).

In contrast to the present findings, Alharthi et al. (2018) reported preferential activity of n-3 PUFA-derived N-acylethanolamines at CB_2_ over CB_1_ cannabinoid receptors. Using Chinese hamster ovary (CHO) cells stably expressing human recombinant CB_1_ or CB_2_ receptors, the authors assessed receptor activation using rapid intracellular calcium and ERK phosphorylation assays.

DHEA, EPEA and n-3 docosapentaenoyl ethanolamide (DPEA) were tested. In the calcium assay, these n-3 N-acylethanolamines produced no detectable responses above background at CB_1_, whereas the CB_1_-selective agonist HU210 produced a clear response of approximately 10% of the ATP-induced calcium response. At CB_2_, DHEA, EPEA and n-3 DPEA produced significant calcium responses, although these were smaller than the response produced by the CB_2_-selective agonist JWH015, which produced a response of approximately 60% of the ATP-induced calcium response. The n-3 N-acylethanolamines also activated CB_2_ in the ERK phosphorylation assay. Thus, under the conditions used by Alharthi et al. (2018), DHEA showed detectable activity at CB_2_ but not CB_1_, with a smaller CB_2_ response than JWH015 [24]. In contrast, DHEA produced a measurable but modest response at CB_1_ in the present study, while no detectable CB_2_ response was observed. Several methodological differences may contribute to these contrasting activity profiles, including the use of CHO cells and calcium- and ERK-based functional readouts by Alharthi et al. compared with the membrane-potential assay in AtT-20 cells used in the present study. In the calcium assay, responses were normalised to a 10 µM ATP-induced calcium response, while HU210 and JWH015 were used as receptor-selective reference agonists for CB_1_ and CB_2_, respectively. The authors also used rapid assay formats of ≤5 min to minimise potential effects of N-acylethanolamine metabolism. These differences in cellular background, functional readout, response normalisation, reference agonists and assay conditions may influence the apparent activity of DHEA and could contribute to the contrasting CB_1_ and CB_2_ profiles observed between studies. Thus, while Alharthi et al. provided evidence for preferential CB_2_ activity of DHEA under their experimental conditions, the present findings demonstrate that DHEA can also produce a measurable CB_1_ response under the conditions tested.

McDougle et al. (2017) also reported weak CB_1_ activation by DHEA in a β-arrestin recruitment assay, with DHEA producing a weaker response than AEA and 2-AG at the concentrations tested [25]. However, this study examined DHEA at a single concentration of 10 µM rather than across a full concentration-response range; therefore, its potency and maximum efficacy could not be determined from these data. In the present study, DHEA showed lower apparent potency and efficacy than AEA and 2-AG. AEA produced a pEC_50_ of 5.79 ± 0.13 and an operational efficacy (τ) value of 5.5±1.9, whereas 2-AG produced a pEC_50_ of 6.29 ± 0.47 and a τ value of 7.73 ± 1.9 at a maximum receptor density. DHEA was therefore the least potent of the three ligands and produced the smallest maximum response under the conditions tested (pEC50 of 5.22 ± 0.1 and a τ value of 1.8 ± 0.8). Together, these findings extend previous evidence for DHEA activity at CB_1_ by providing a concentration-dependent functional assessment in the membrane-potential assay used in this thesis. They also allow the apparent potency and operational efficacy of DHEA to be compared directly with those of AEA and 2-AG under the same experimental conditions.

Previous studies have proposed that EPA and DHA may influence CB_1_ and CB_2_ receptor signalling indirectly by altering membrane lipid composition, receptor localisation, or membrane fluidity rather than acting as direct receptor agonists [26]. In the present study, however, DHA did not directly activate CB_1_, and pretreatment with DHA for either 5 minutes or 1 hour did not significantly alter CB_1_-mediated responses to the PUFA-derived ligand, CP55940 or THC. These findings suggest that, under the conditions examined, DHA did not measurably modulate CB_1_ receptor responsiveness, despite the possibility that membrane- or lipid-mediated mechanisms may occur under other experimental conditions. Differences in experimental conditions, receptor expression systems, cell models, ligand concentrations, exposure duration, and assay sensitivity may contribute to discrepancies between our findings and previous reports.

### Receptor Density and Ligand Efficacy

Modulating receptor expression via tetracycline induction revealed that the apparent efficacy of CP55940, DHEA, AEA, 2-AG and 2-AG ether at CB_1_ receptors, and CP55940, 2-AG and 2-AG ether at CB_2_ receptors, increased with receptor density. These findings are consistent with previous evidence that changes in receptor density can influence agonist responses and apparent efficacy [27]. Grim et al. (2016) demonstrated that reducing CB_1_ receptor density altered the responses to cannabinoid agonists, with greater effects observed for agonists with lower efficacy. More directly relevant to the present study, Sachdev et al. (2019) used the AtT-20-CB_1_ cell system to investigate cannabinoid agonist efficacy by reducing functional CB_1_ receptor availability with the irreversible antagonist AM6544 and applying the Black and Leff operational model. They reported higher operational efficacy for 2-AG (τ = 60 ± 27) than AEA (τ = 5 ± 2) [28]. Similarly, in the present study, 2-AG showed higher operational efficacy (τ = 7.73 ± 1.9) than AEA (τ = 5.5 ± 1.9). Thus, the relative efficacy of 2-AG and AEA was consistent between the two studies, although the absolute τ values differed, particularly for 2-AG. This difference should be interpreted cautiously because the studies used different approaches to manipulate receptor availability: Sachdev et al. reduced functional CB_1_ receptor number through irreversible receptor depletion, whereas the present study increased CB_1_ receptor expression through tetracycline induction. Furthermore, the absolute τ values depend on the functional CB_1_ receptor density and receptor-effector coupling in the respective cell systems, which may differ between the two studies.

The two approaches therefore provide complementary information. Receptor depletion, as used by Sachdev et al. (2019), reduces receptor reserve and allows differences in agonist efficacy to be quantified using the operational model. In contrast, increasing receptor expression in the present study allowed us to examine whether greater receptor availability enhanced responses to ligands with detectable activity and whether it was sufficient to reveal activity in ligands that did not produce detectable responses at lower receptor expression. In the present study, increasing receptor expression enhanced responses to ligands that activate CB_1_ or CB_2_, whereas the other PUFAs and their metabolites did not show a receptor density-dependent response under the experimental conditions used.

### G Protein-Dependent Mechanisms of PUFA Signalling

To further investigate the mechanisms underlying ligand-induced hyperpolarisation, we examined the contribution of pertussis toxin (PTX)-sensitive Gi/o signalling and considered these findings alongside the receptor-expression experiments. The reference cannabinoid agonist CP55940 produced substantially greater responses in both CB_1_- and CB_2_-expressing cells than in empty-vector (EV) cells, and these responses were significantly reduced following PTX treatment. This pattern is consistent with the established coupling of CB_1_ and CB_2_ receptors to Gi/o proteins and supports the involvement of PTX-sensitive Gi/o signalling in CP55940-induced hyperpolarisation [29, 30].

A similar relationship between receptor expression and PTX sensitivity was observed for several endocannabinoid-related ligands. AEA and DHEA produced enhanced responses in CB_1_-expressing cells, while 2-AG and 2-AG ether produced greater responses in both CB_1_- and CB_2_-expressing cells. In the PTX experiments, AEA and DHEA responses were sensitive to PTX in CB_1_-expressing cells, whereas 2-AG and 2-AG ether responses were sensitive to PTX in both CB_1_- and CB_2_-expressing cells. These findings provide convergent evidence that the receptor-dependent responses produced by these compounds involve PTX-sensitive Gi/o signalling. The finding with DHEA is particularly interesting because omega-3 ethanolamides, including DHEA, have previously been shown to interact functionally with CB_1_ and CB_2_ receptors, although their cellular effects are not necessarily mediated exclusively through cannabinoid receptors [18]. Taken together, the receptor-expression and PTX experiments support the involvement of cannabinoid receptor-associated Gi/o signalling in the responses to CP55940, AEA, 2-AG, 2-AG ether and DHEA.

In contrast, the parent PUFAs and several PUFA-derived metabolites showed a different pharmacological profile. EPA, DHA, γ-LA, γ-LEA, EPEA and 2-LG did not produce responses that were significantly greater in CB_1_- or CB_2_-expressing cells than in EV cells, indicating that their responses were not selectively dependent on cannabinoid receptor expression. Consistent with this observation, most of these compounds were not significantly affected by PTX. Thus, their very little hyperpolarising effects cannot readily be explained by canonical CB_1_/CB_2_-Gi/o signalling. Instead, these responses may involve cannabinoid receptor-independent mechanisms. This interpretation is compatible with the established ability of PUFAs to modulate ion channels and membrane proteins through direct interactions with channel proteins as well as through effects on the surrounding lipid environment [31, 32].

Although PTX significantly reduced the EPA response in CB_1_ cells, EPA did not produce a significantly greater response in CB_1_ cells than in EV cells. Therefore, the PTX-sensitive component of the EPA response cannot be specifically attributed to CB_1_ activation. One possible explanation is that EPA influences an endogenous PTX-sensitive pathway present in the parental AtT-20 cells. These cells express endogenous somatostatin receptors, which can couple to Gi/o proteins and regulate membrane potential [33]. Other endogenous Gi/o-coupled receptors may also contribute to the response. However, the involvement of somatostatin receptors was not directly examined in the present study and remains a possible explanation rather than an established mechanism.

In the present study, the EPA-induced response was also reduced following treatment with the CB_1_ antagonist rimonabant. However, rimonabant is not selective for CB_1_ and has been reported to interact with other targets [34]. Consequently, the reduction in the EPA response following rimonabant treatment cannot be interpreted as evidence of specific CB_1_ involvement. This finding should instead be considered alongside the observation that EPA also induced hyperpolarisation in EV cells. Taken together, the PTX sensitivity observed previously and the reduction in the response following rimonabant treatment indicate that EPA-induced hyperpolarisation is sensitive to pharmacological interventions associated with cannabinoid receptor signalling, but do not establish that the response is mediated specifically by CB_1_. Further studies using selective CB_1_ and somatostatin receptor antagonists, or genetic approaches, would help distinguish the contribution of CB_1_ from that of endogenous signalling pathways. Overall, these findings suggest that EPA-induced hyperpolarisation may involve multiple signalling pathways rather than being attributable solely to direct CB_1_ activation.

Taken together, the PTX findings support a distinction between the ligands that showed evidence of cannabinoid receptor-dependent activity and those whose responses were largely independent of detectable cannabinoid receptor-associated Gi/o signalling. The PTX sensitivity of CP55940, AEA, DHEA, 2-AG and 2-AG ether was consistent with the receptor-expression data, strengthening the interpretation that their hyperpolarising effects involve cannabinoid receptor-associated Gi/o signalling. In contrast, the lack of PTX sensitivity observed for most of the parent PUFAs and other PUFA-derived metabolites, together with the absence of receptor-selective responses, suggests that their effects are unlikely to be predominantly mediated through canonical CB_1_/CB_2_-Gi/o signalling. Instead, these compounds may influence membrane potential through alternative receptor-independent mechanisms.

The findings also highlight the limitations of using PTX sensitivity alone to infer receptor-mediated Gi/o signalling. PTX primarily disrupts signalling mediated by susceptible Gi/o proteins and therefore cannot establish which receptor is responsible for a PTX-sensitive response [35]. In addition, cannabinoid receptors can engage multiple downstream signalling pathways, and different ligands may preferentially activate distinct pathways, a phenomenon commonly referred to as biased or functionally selective signalling [30]. Thus, the absence of PTX sensitivity does not necessarily exclude receptor involvement, while PTX sensitivity alone does not establish that a particular receptor mediates the response. In the present study, the combined use of receptor-expression and PTX experiments therefore provides a more informative assessment of the mechanisms underlying lipid-induced hyperpolarisation than either approach alone.

Overall, the combined findings indicate that lipid-induced hyperpolarisation in AtT-20 cells involves more than a single signalling mechanism. CP55940 and the endocannabinoid-related ligands AEA, 2-AG and 2-AG ether showed a clear relationship between cannabinoid receptor expression and PTX-sensitive responses, while DHEA showed a similar CB_1_-associated pattern. Most parent PUFAs and other PUFA-derived metabolites, in contrast, produced small hyperpolarising effects that were neither selectively dependent on CB_1_/CB_2_ expression nor sensitive to PTX, supporting the involvement of cannabinoid receptor-independent mechanisms. EPA was an important exception, showing PTX sensitivity in CB_1_-expressing cells despite the absence of a significant CB_1_-dependent response. This finding raises the possibility of an endogenous PTX-sensitive pathway contributing to its effect. Collectively, these results support the involvement of both cannabinoid receptor/Gi/o-dependent and cannabinoid receptor-independent mechanisms in lipid-induced membrane hyperpolarisation in AtT-20 cells.

### Implications for Cannabinoid Pharmacology and Future Research

Our study sheds light on the pharmacological impact of dietary PUFAs and their bioactive metabolites. Notably, certain PUFA-derived compounds, such as DHEA, interact functionally with endocannabinoid receptors. This suggests that prolonged PUFA intake might influence endocannabinoid metabolism, alter receptor expression, or affect downstream signalling pathways. Distinguishing the specific effects of PUFAs and their metabolites on cannabinoid signalling could open new avenues for therapeutic development. Unlike endogenous cannabinoids or synthetic agents like CP55940 that directly target cannabinoid receptors, PUFAs may act through diverse molecular pathways, underscoring the need for further research to fully understand their cellular mechanisms.

## CONCLUSION

This study provides further insight into how PUFAs and their metabolites interact with cannabinoid receptors in cellular models. The differences in responses observed between the compounds suggest that their effects on cannabinoid receptor signalling may depend on the specific lipid structure, reflecting the complexity of lipid-mediated signalling. While classical cannabinoid ligands such as AEA, 2-AG, and 2-AG ether strongly activate CB_1_ and CB_2_ receptors, most tested PUFAs and their metabolites don’t exhibit receptor-mediated effects. Notably, DHEA is a low-efficacy agonist at the CB_1_ receptor. The lack of significant receptor activation by other PUFAs, and the 9:3:1 EPA:DHA:γ-LA ratio in both CB_1_ and CB_2_ receptors, challenge assumptions about ECS-mediated PUFA interactions and emphasise the need for further investigation. By elucidating these mechanisms, we can better harness the potential of PUFAs to modulate cellular responses and advance therapeutic strategies in cannabinoid research. Our findings expand the understanding of how dietary fatty acids and their metabolites can modulate ECS-related signalling and provide a basis for further investigation of their potential roles in processes associated with neuroinflammation, pain modulation, and metabolic regulation. Future research should explore these interactions in vivo to refine our understanding of lipid signalling pathways and their implications for cannabinoid pharmacology, highlighting opportunities for nutritional and pharmacological interventions targeting the ECS.

