## Supplementary Information for "Beyond Classical Endocannabinoids: DHEA Highlights Distinct Effects of PUFA-Derived Lipids on Cannabinoid Receptor Signalling"

### Supplementary Material

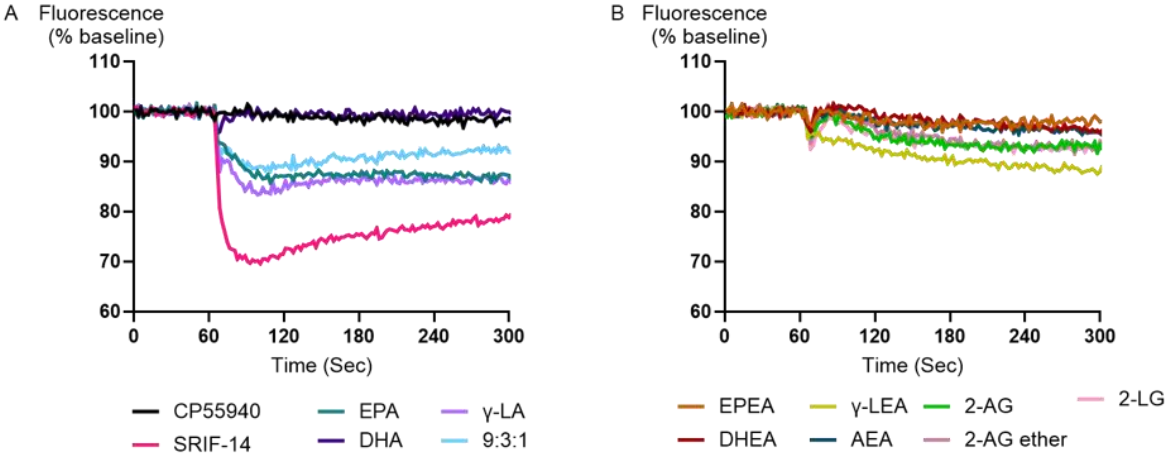


**Supplementary Figure 1**: Representative traces of PUFAs and their endocannabinoid-related metabolites at 30 µM and CP55940 and SRIF-14 at 100 nM in AtT-20-EV cells.

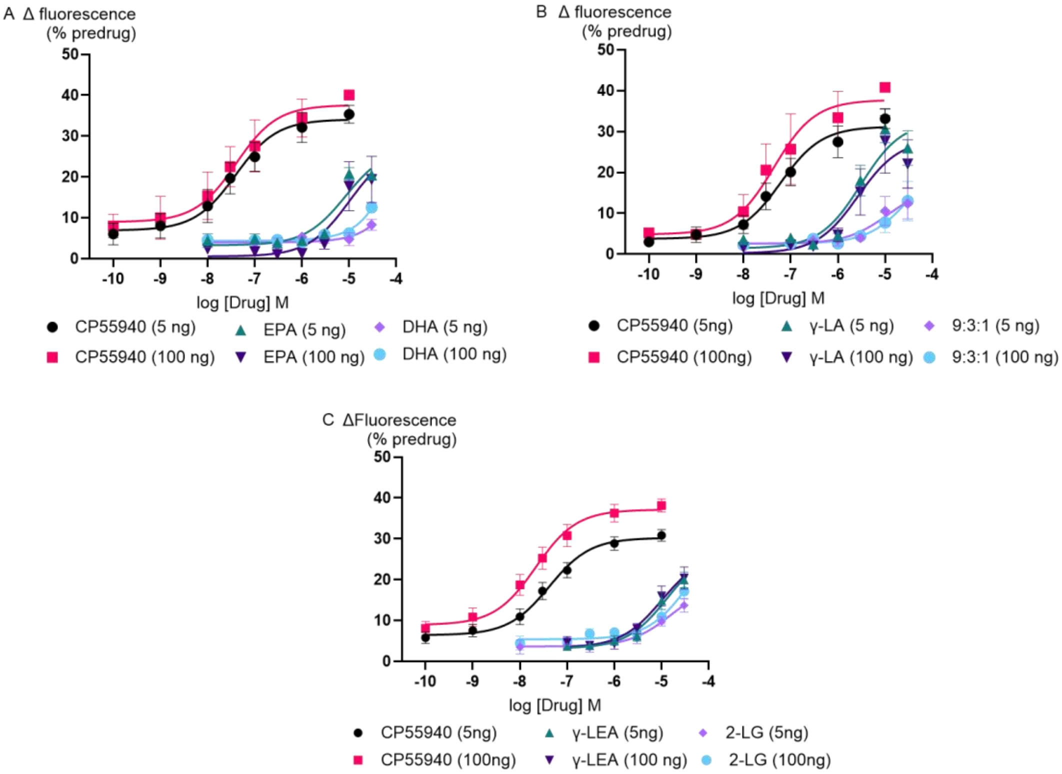


**Supplementary Figure 2:** Concentration-response curves for PUFAs and their endocannabinoid-related metabolites at two different concentrations of tetracycline induction in AtT-20 $CB_1$ cells. The CRCs were fitted using a three-parameter logistic equation; each data point represents the mean ± SEM from 3 independent experiments (except γ-LEA, n=6) conducted in duplicate.

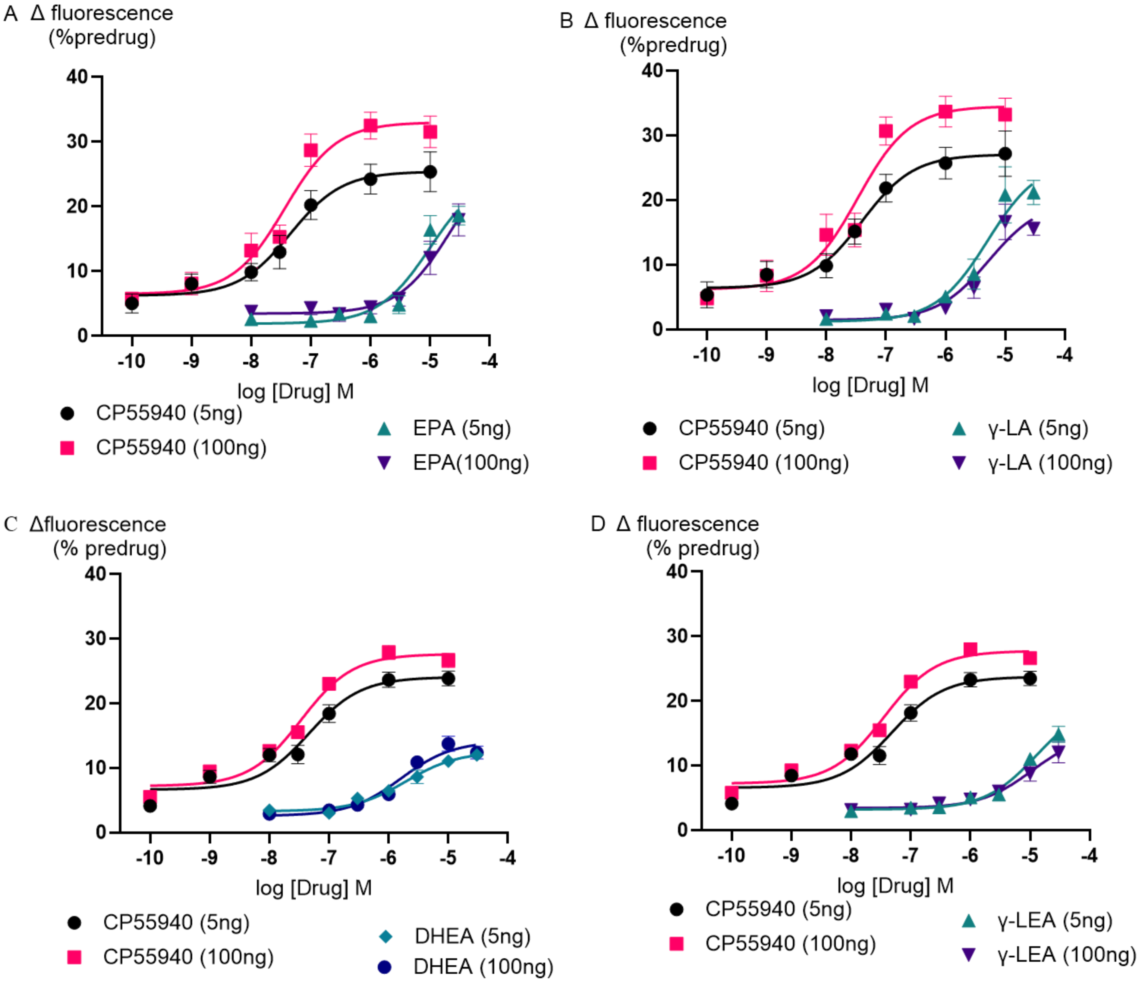


**Supplementary Figure 3:** Concentration-response curves for PUFAs and their endocannabinoid-related metabolites at two different concentrations of tetracycline induction in AtT-20 $CB_2$ cells. The CRCs were fitted using a three-parameter logistic equation; each data point represents the mean ± SEM from 6 independent experiments (except EPA, n=4 and γ-LA, n=3) conducted in duplicate.

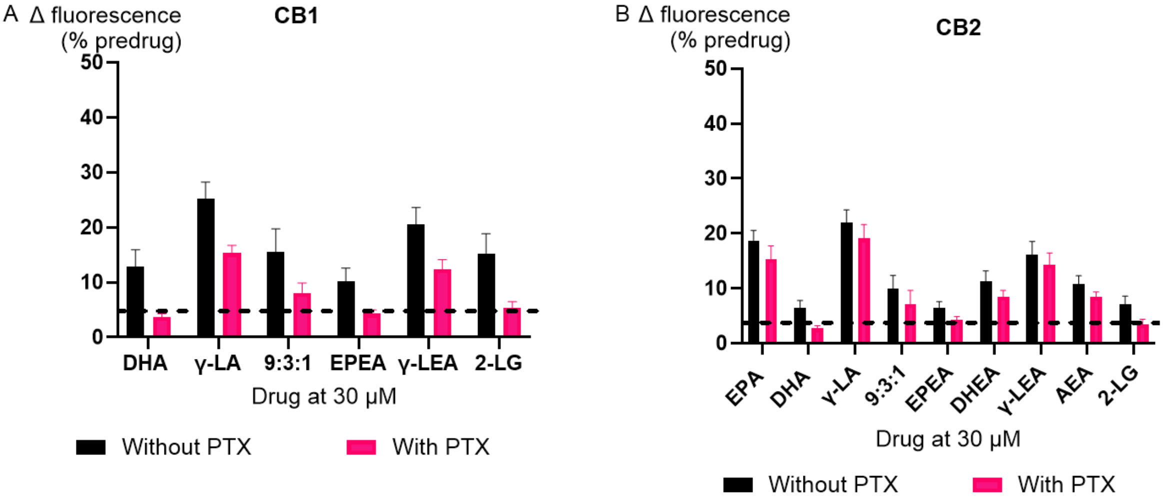


**Supplementary Figure 4:** Effects of PUFAs, their metabolites (30 µM), and CP55940 (100 nM) on AtT-20 $CB_1$ (A) and $CB_2$ (B) cells, with or without PTX (100 ng/ml) pre-incubation for 24 hours. Data are presented as mean ± SEM (n = 6). The dotted line represents the inherent minimum variance (zero point of the assay), calculated by subtracting two vehicle traces in each experiment.

**Supplementary Table 1:** Concentration-response parameters for the response of PUFAs and their endocannabinoid-related metabolites in AtT-20 $CB_1$- and $CB_2$-expressing cells.

| **Drugs** | **$E_{max}$ ± SEM** | | **$pEC_{50}$ + SEM** | |
|---|---|---|---|---|
| | **$CB_1$** | **$CB_2$** | **$CB_1$** | **$CB_2$** |
| **EPA** | 21.1 ± 1.98 | 18.79± 5.69 | 5.08 ± 0.06 | 4.67 ± 0.32 |
| **DHA** | n.d | - | n.d | - |
| **γ-LA** | 24.71 ± 2.51 | 20.44 ± 2.10 | 5.67 ± 0.1 | 5.27 ± 0.22 |
| **9:3:1** | n.d | - | n.d | - |
| **EPEA** | 1.18 ±0.99 | - | n.d | - |
| **DHEA** | - | 13.56 ± 1.18 | - | 5.79 ± 0.15 |
| **γ-LEA** | 16.44 ± 1.86 | 13.17 ± 1.61 | 5.28 ± 0.1 | 4.97 ± 0.26 |
| **2-LG** | 23.56 ± 25.44 | - | 4.61 ± 0.89 | - |

“n.d.” indicates not determined, and “-” indicates that a CRC was not constructed because the response at 30 µM did not differ between $CB_1$- or $CB_2$-expressing cells and EV cells except for DHEA it indicates the data are present in Table 2. AtT-20 Flp-In T-REx cells expressing $CB_1$ or $CB_2$ receptors were induced with 100 ng/mL tetracycline. Each data point represents the mean ±

SEM from at least 6 independent experiments conducted in duplicate, except EPA ($n = 4$) and γ-LA ($n = 3$) in $CB_2$-expressing cells.

**Supplementary Table 2:** Responses of PUFAs and related endocannabinoid metabolites in AtT-20 cells expressing $CB_1$ or $CB_2$ receptors at varying levels of cell surface expression.

| PUFAs | $E_{max}$ ± SEM | | | | $pEC_{50}$ ± SEM | | | |
| --- | --- | --- | --- | --- | --- | --- | --- | --- |
| | **$CB_1$** | | **$CB_2$** | | **$CB_1$** | | **$CB_2$** | |
| | **5 ng** | **100 ng** | **5 ng** | **100 ng** | **5 ng** | **100 ng** | **5 ng** | **100 ng** |
| **EPA** | 25.01 ± 0.97 | 27.48 ± 8.07 | 22.00 ± 0.99 | 18.79± 5.69 | 5.07 ± 0.23 | 5 ± 0.38 | 5.0 ± 0.19 | 4.67 ± 0.32 |
| **DHA** | 5.76 ± 1.03 | 11.67 ± 4.87 | - | - | n.d | n.d | - | - |
| **γ-LA** | 32.58 ± 5.02 | 28.73 ± 7.27 | 25.97 ± 2.85 | 20.44 ± 2.10 | 5.51± 0.22 | 5.57 ± 0.33 | 5.29 ± 0.2 | 5.23 ± 0.22 |
| **9:3:1** | 15.66 ± 5.52 | 20.36 ± 11.72 | - | - | 4.95 ± 0.47 | 4.47 ± 0.74 | - | - |
| **DHEA** | - | **-** | 11.32 ± 0.75 | 13.56 ± 1.18 | - | - | 5.44 ± 0.17 | 5.23 ± 0.2 |
| **γ-LEA** | 25.10 ± 3.17 | 23.45 ± 3.85 | 16.67 ± 1.96 | 13.17 ± 1.61 | 4.89 ± 0.22 | 5.02 ± 0.27 | 4.54 ± 0.45 | 4.2 ± 0.51 |
| **2-LG** | 13.02 ± 1.62 | 13.86 ± 2.70 | - | - | 4.8 ± 0.33 | 4.42 ± 0.48 | - | - |

Different levels of $CB_1$ and $CB_2$ cell surface expression in AtT-20 cells were achieved using low (5 ng/ml) and high (100 ng/ml) tetracycline induction concentrations. Responses are expressed as a % change in fluorescence from baseline, and potency values are derived from CRCs. “n.d” indicates not determined, while “-” denotes “not tested” except for DHEA, which represents that the data is present in Table 2.3. CP55940 is included for comparison. Data are presented as the mean ± SEM of at least six independent experiments, except for EPA ($n=4$) and γ-LA ($n=3$) in AtT-20 $CB_2$ cells. One-way ANOVA was performed to compare the responses of PUFAs and their endocannabinoid-related metabolites between the two different tetracycline concentrations for both AtT-20 $CB_1$ and $CB_2$ cells. None of them showed a statistically significant difference ($p < 0.05$) between the two tetracycline induction concentrations.
